# Personalization versus Model Complexity in Wearable Stress Detection: A Four-Dataset Evaluation of Label-Free Adaptation

**DOI:** 10.64898/2026.12.30.777655

**Authors:** Osman Yildiz, Abdulhamit Subasi

## Abstract

Wearable stress detectors often rank a new user’s windows well yet misplace that user’s decision threshold. We asked how much label-free personalization helps, what carries the gain, and whether a graph model adds to it. Label-free means using no stress label of the new user, only an initial rest period and the unlabeled recording. We personalized a physiological attention multi-graph model (PAMG-AT-P), logistic regression, LightGBM and XGBoost with the same inputs on four public datasets (105 participants). EmoPairCompete was opened once, for a pre-registered task-versus-rest test. Personalization raised mean balanced accuracy in all evaluated model–dataset combinations, by 3.3 to 11.4 points for the classical families. The gain came from the combined pipeline, not one component. On the locked test, balanced accuracy was 62.7% for a population LightGBM and 73.5% for the personalized graph model (+10.9 points, 95% confidence interval 5.7 to 15.8); a classical pipeline with the same inputs also reached 73.5%. The two did not differ detectably, but equivalence within ±3 points was not shown. These results are offline; online, the gain held on two of three development datasets. Under a common split, four recent published systems trailed PAMG-AT-P on 64 wrist participants by 5.5 to 23.7 points.

## 1. Introduction

Chronic stress is linked to cardiovascular, metabolic and mental health problems [1], and self-reports cannot follow it as it happens [2]. Wearable sensors record the autonomic response continuously: sympathetic activation raises heart rate, lowers heart rate variability, increases skin conductance and shifts peripheral temperature [3,4]. A deployed detector meets people it was never trained on, so the relevant evaluation holds each test participant out of training.

Under such evaluation, the errors have a specific shape. In our earlier graph model, the physiological attention multi-graph model with adaptive topology (PAMG-AT) [5], re-evaluated on WESAD with leak-free input scaling, the mean per-participant area under the receiver operating characteristic curve (AUROC) on chest signals was 0.990 while balanced accuracy was 90.0%. Within a participant, stress windows almost always scored higher than rest windows; errors arose because, for some participants, the whole score distribution sat on the wrong side of the fixed threshold. For these participants, part of the error is a person-specific offset rather than a poor ranking; Section 4.7 tests how much of the personalization gain such offsets explain on all four datasets.

This points to personalization: adapting the model to each new user. Personalizing a stress model from a new user’s baseline or unlabeled recording is known to help [6–8], and per-person decision thresholds have been reported for wearable stress detection [9,10]. Tervonen et al. [11] compared baseline, continual and whole-session personal normalization on two stress and two cognitive-load datasets, with feature-based classifiers and a foundation model, and found that normalizing on the person’s whole unlabeled data beat every baseline-only method. Akkaya [12] found on three datasets, under leakage-controlled leave-one-subject-out evaluation, that compact deep models did not surpass gradient boosting, and the per-subject recalibration there used labels of the new user. These studies leave open whether a decision cut set without any label of the new user adds to session normalization, whether the gain holds across several stress datasets when it is measured with paired per-participant intervals and every choice is made on validation participants, whether a graph architecture adds anything once classical pipelines receive the same unlabeled personal information, and how such a personalized model compares with recently published methods when all of them are run in one evaluation. The last question concerns information parity in model comparison: a gain credited to a new model is meaningful only if the comparator had access to the same transductive information about the test user.

We study these questions on four public datasets as a systematic investigation of the effectiveness, mechanisms and limits of label-free personalization, with a graph model as one of the compared model families. We built PAMG-AT-P, the personalized version of PAMG-AT (P for personalized), which personalizes the PAMG-AT feature graph without any stress label of the new user, and gave logistic regression, LightGBM and XGBoost exactly the same personal inputs. For each model family we compared the personalized version with a population version that does not use the person’s session. Three datasets served development; the fourth, EmoPairCompete, was opened once, for a pre-registered test. The graph model serves as an experimental vehicle for the personalization question, not as the main methodological contribution. The first three contributions below are the main ones; the others qualify them:

- A four-dataset, four-family measurement of label-free personalization under target-label leakage-controlled, nested evaluation, adding a label-free per-person decision cut to session-level normalization [11]: the mean gain was positive in all evaluated model–dataset combinations, and its 95% confidence interval (CI) excluded zero for every family on PhysioNet, Stress-Predict and EmoPairCompete (Section 4.1).
- A comparison of a graph model with classical pipelines given the same personal inputs, chosen by the same validation rule: no dataset showed a resolvable difference, and equivalence within ±3 points could not be shown either (Section 4.9), in line with feature-versus-deep comparisons made without this control [11,12] (Section 4.2).
- A pre-registered test on a dataset never used in development, with three questions and verdict sentences fixed before the run, and session-level robustness analyses added afterwards (Section 4.3).
- A decomposition of the gain: a component ablation, two stronger population baselines and an oracle-threshold analysis show that the gain belongs to the combined pipeline, survives a tuned global threshold on two of four datasets, and combines threshold alignment with better within-person ranking (Sections 4.6 and 4.7).
- The practical limits of the gain: online (causal) and few-shot modes, and the amount of unlabeled data needed (Section 4.8).
- A comparative re-evaluation of four recent published wrist stress methods under a common split, run from their released code in the same folds, with each method’s variant chosen on validation participants and its better decision rule taken on the test participants: PAMG-AT-P was more accurate than all four on the wrist datasets, by 5.5 to 23.7 points (Section 4.5).

## 2. Related Work

### Evaluation of wearable stress detection

WESAD [13] is the most used benchmark. Accuracies above 95% are common under within-participant validation [14], while leave-one-subject-out results are lower [15], and generic models trail person-specific ones, 83.9% vs. 98.9% [16]. Holding the participant out is not sufficient: standardizing each participant over the whole recording lets the test participant’s stress data shape the input scaling [17], which inflates subject-independent balanced accuracy by 3–13 points [18]; calibration on a leading rest segment excluded from testing avoids this [7,19]. Once such leakage is controlled, feature-based classifiers often match or beat deep models [12,20], although other comparisons favor deep models [21]. Recent methods with public code include a cross-corpus evaluation, iso-HR [22], of eight electrodermal activity (EDA), temperature and heart-rate features with a training-free rule that counts skin conductance responses (SCRs), ActStress-Bench [23], a benchmark of feature-based and deep fusion models on WESAD and the PhysioNet dataset, TimePatch-SSL [24], a self-supervised time-patch Transformer, and VIAStress [25], a variational instance-adaptive model of blood volume pulse (BVP) and EDA. They used different windows, labels and participant splits, so their published numbers cannot be compared with each other or with ours, and Section 3.7 runs them in our split; for graph models, structure-agnostic baselines matched graph neural networks on many benchmarks under one protocol [26].

### Graph models for physiological signals

Graph attention networks [27,28] have been applied to electroencephalography (EEG) [29] and to multimodal peripheral signals for emotion recognition [30,31] and stress detection on WESAD, with one node per signal or channel [32–34]. PAMG-AT uses one node per feature, with attention first within and then across signals. Graphs whose nodes are a new subject’s unlabeled samples are established in EEG emotion recognition [35].

### Personalization without labels

Stewart et al. [6] conditioned a neural process on the new person’s baseline segment; Tervonen et al. [7] calibrated new users on 3–8 minutes of baseline data, and Tervonen et al. [11] compared baseline, continual and whole-session personal normalization on four stress and cognitive-load datasets, where whole-session normalization was best and a foundation model gained little from any of them while matching feature-based classifiers; Simon and Chétouani [8] retrieved patterns from the user’s own unlabeled history. Personal clustering with decision-level smoothing is a published classical recipe [36], and personal thresholds were reached without retraining by Ginting et al. [9]. A personalized model can therefore be compared fairly only with classical pipelines that receive the same per-person information, which is the design of this study.

## 3. Materials and Methods

Figure 1 outlines the study: four public datasets, causal window features, an evaluation that keeps target labels out of every step, a personalized and a population version of each of four model families, and a paired decision per participant. The label-free personal inputs, offered only to the personalized versions, are described in Section 3.3; the graph model is detailed in Figure 2.

**Figure 1.**
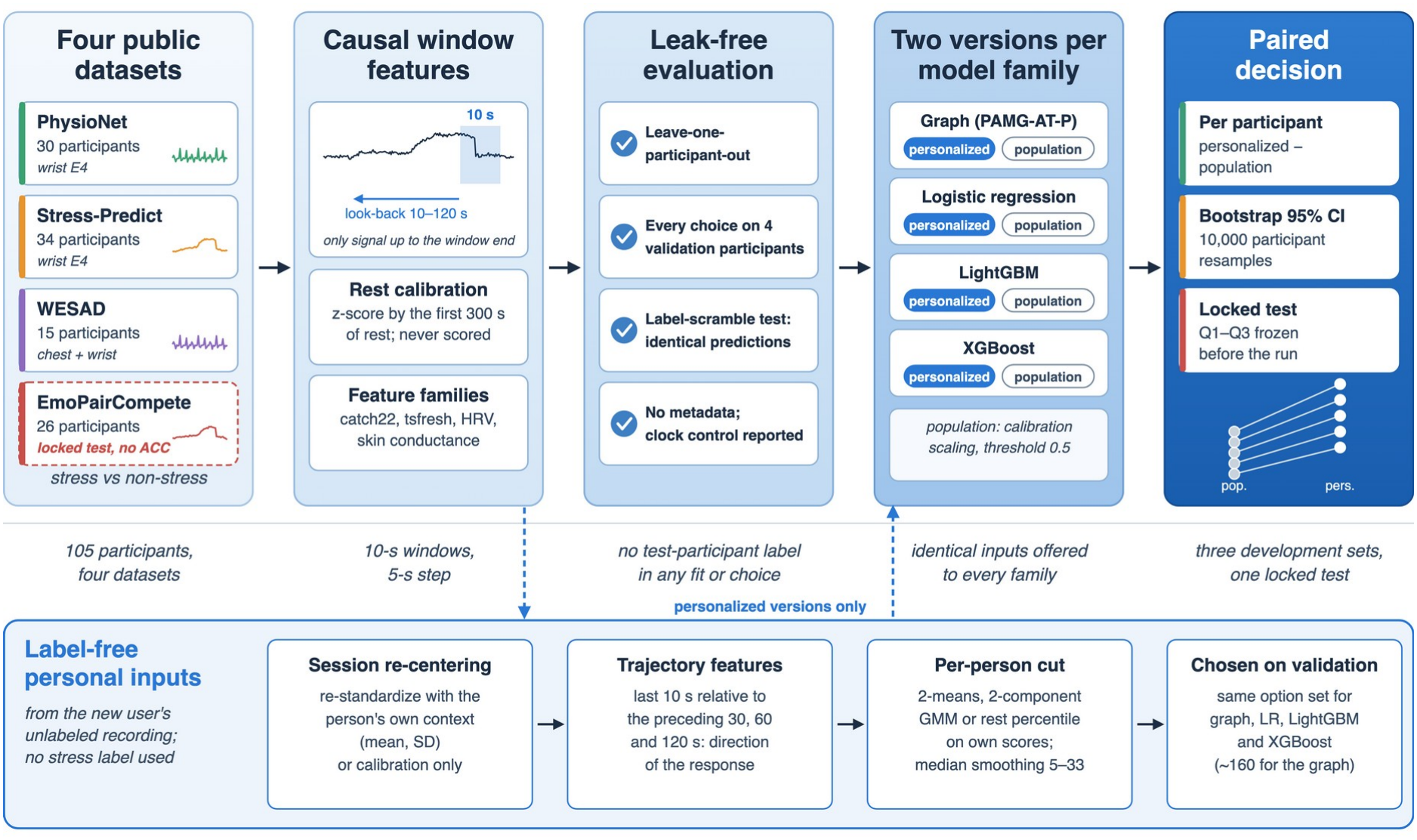
Study design. Top row, from left: the four datasets (EmoPairCompete held out as the pre-registered locked test, without the accelerometer), causal 10-s window features with rest calibration, the target-label leakage-controlled evaluation, the two versions of each model family, and the paired per-participant decision. Bottom band: the label-free personal inputs, computed from the new user’s unlabeled recording and offered to the personalized versions only.

**Figure 2.**
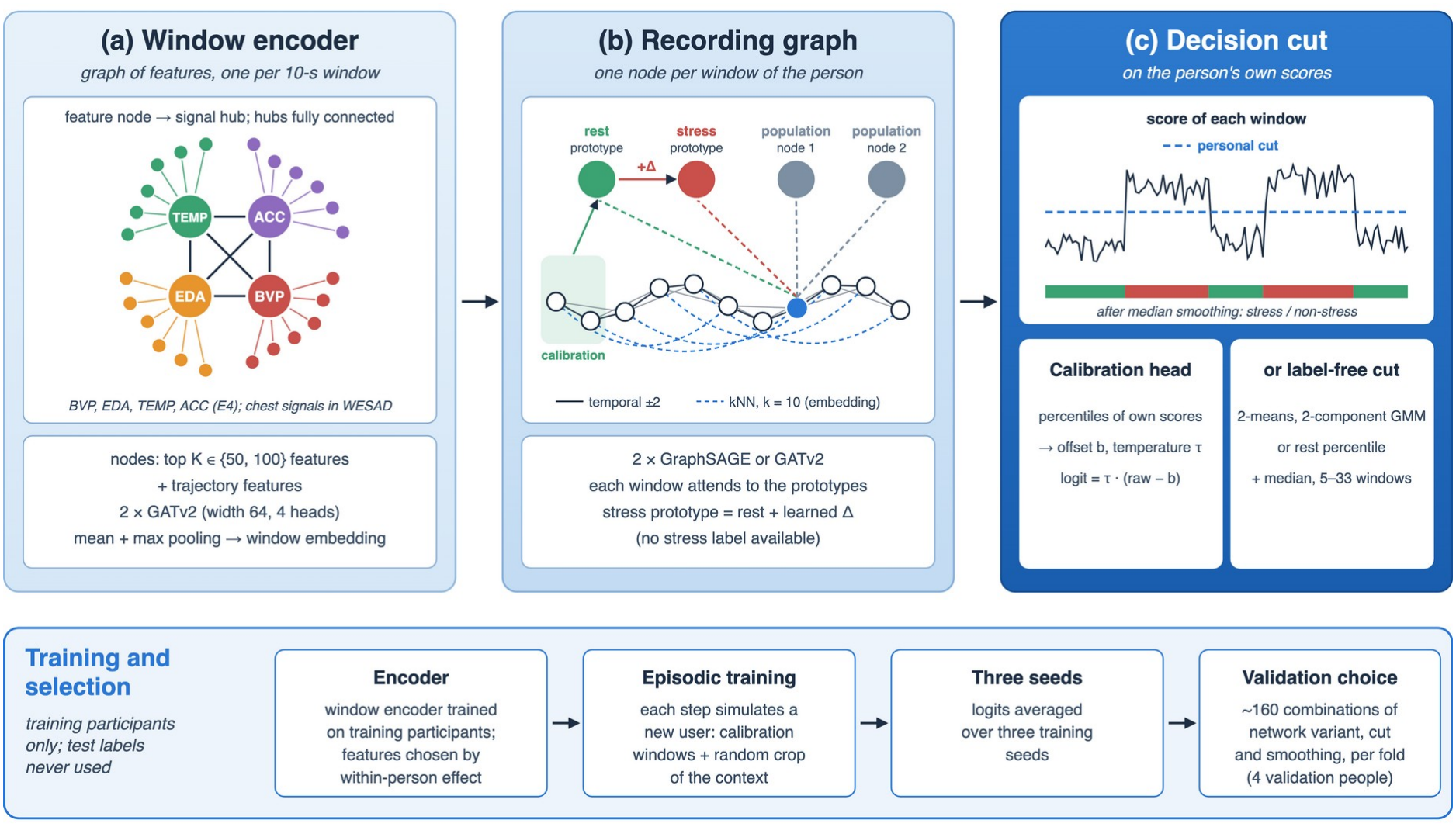
PAMG-AT-P. (a) The window encoder: a graph of the window’s features, each linked to the hub of its signal, read by two GATv2 layers. (b) The recording graph: one node per window of the person, linked to its temporal and embedding neighbors; each window attends to a rest prototype from the calibration windows, a stress prototype placed at a learned offset from it, and two population nodes. (c) The decision cut on the person’s own scores, by a calibration head or a label-free cut, followed by median smoothing. Bottom band: training and selection, using training and validation participants only.

### 3.1. Datasets

Four public datasets were used (Table 1). Stress windows were labeled stress and rest or baseline windows non-stress.

**Table 1.** Datasets.

| Dataset | Role | Participants | Device | Stressor |
|---|---|---|---|---|
| PhysioNet induced-stress | development | 30 | wrist E4 | Stroop, trail making, opinion tasks, subtraction |
| Stress-Predict | development | 34 | wrist E4 | Stroop, interview, hyperventilation |
| WESAD | development | 15 | chest RespiBAN + wrist E4 | Trier Social Stress Test |
| EmoPairCompete | pre-registered locked test | 26 (13 pairs, 6 sessions) | wrist E4, no accelerometer | competitive tangram puzzle |

#### PhysioNet induced-stress sessions [37]

Empatica E4 recordings during a Stroop test, a trail-making test, two opinion tasks and subtraction, with stages reconstructed from the wristband button tags. After five exclusions based on window counts and channel availability alone, 30 participants remained.

#### Stress-Predict [38]

Empatica E4 recordings during a Stroop test, an interview and a hyperventilation task separated by rest. Labels came from the authors’ per-second label file, which has no entries for S01, so 34 participants (S02–S35) were analyzed.

#### WESAD [13]

15 participants with a chest RespiBAN and a wrist E4 during baseline, amusement, a Trier Social Stress Test [39] and meditation. Stress was labeled stress, and baseline and amusement non-stress; meditation was not used.

#### EmoPairCompete [40]

26 people in 13 pairs, recorded in six sessions, competing in a collaborative tangram puzzle while wearing an E4 (BVP, EDA and temperature; no accelerometer). Each of four rounds had about 5 min of pre-task rest, 5 min of puzzle and 5 min of recovery; puzzle phases were labeled stress and both rest phases non-stress, so the stress label here is a task-based proxy, not a measured stress response. We inspected only the structure of the release before the pre-registration was frozen.

### 3.2. Target-Label Leakage-Controlled Evaluation

#### Label-free personalization

In this study, label-free personalization means personalization without access to stress-class labels of the target participant, assuming an identifiable initial resting calibration period and access to unlabeled physiological measurements. The rest period is prior knowledge about the participant’s state, so the setting is not fully unsupervised. Outside the laboratory, such a period would have to be identified by an explicit instruction (for example, a few minutes of seated rest when the device is first worn) or by a rule on low motion and stable heart rate; we did not evaluate either. On EmoPairCompete, the phase files were cut at the participants’ button presses, so window boundaries follow the protocol (Section 5.5).

The protocol applies to every model, graph or classical. No label of a test participant reaches any model fit or selection decision. The personal inputs of Section 3.3 do use the participant’s unlabeled measurements, including those recorded during stress phases; this transductive use is permitted by design and is given to every model family.

#### Rest calibration

Each participant’s features are z-scored with the mean and standard deviation of a leading rest segment (the first 300 s of the first rest phase), which is never scored.

#### Causal features

Every feature of a 10-s window (5-s step) is computed only from signal recorded up to the end of that window, with look-backs of 10 to 120 s, among them catch22 [41], tsfresh features [42], heart-rate variability [43] and skin-conductance statistics. Trajectory features describe how far the last 10 s moved relative to the preceding 30, 60 and 120 s, that is, the direction of a response rather than its level.

#### Context and scored windows

A participant’s context is every window that does not overlap the calibration segment. It is label-free but includes the stress phases and assumes the completed recording, so every quantity computed from the person’s recording (re-centering statistics, recording-graph nodes, label-free cuts) uses the context. A unit test confirms that the context does not change when the labels are scrambled.

#### Folds

Development used leave-one-participant-out folds; in each fold, four further participants formed the validation set and the rest the training set. Every choice, from input normalization and feature count to network variant, decision cut and early stopping, was made on the validation participants. A preflight test corrupted the test participant’s labels and required bit-identical predictions. No metadata (subject, time stamps, stage, recording position) entered any model. A logistic regression on elapsed time alone (the clock) was run as a control, because protocol schedules can separate stress from rest without physiology; it is reported for all four datasets (Section 4.1). Per-fold choices were nested in this way, but study-level design decisions (the feature bank, the search spaces and the locked-test mode) were made during development on the three development datasets and are not nested (Section 5.5).

### 3.3. Personal Inputs

Personalization in this study uses three label-free inputs, available to every model family:

1. **Session re-centering:** each participant’s calibrated features are standardized again with the mean and standard deviation of that participant’s own context. Validation chooses among calibration scaling alone, re-centering, or both concatenated.
2. **Trajectory features** (Section 3.2).
3. **A per-person decision cut** on the person’s own scores: the fixed 0.5 threshold, the midpoint of a two-means clustering, a two-component Gaussian mixture, or a percentile of the person’s calibration scores, each optionally after temporal median smoothing over 5 to 33 windows.

These steps use no label, but they use the test participant’s unlabeled recording; they are transductive, and the classical comparators receive the same options. Session re-centering is the whole-recording standardization that inflates subject-independent results when it is applied silently (Section 2); here it is declared as a personal input, offered to every personalized version and withheld from every population version, so Section 4.1 shows its effect instead of hiding it.

### 3.4. Graph Model: PAMG-AT-P

PAMG-AT-P has three levels (Figure 2). The **window encoder** represents each 10-s window as a graph whose nodes are features: the top K ∈ {50, 100} features, selected on training participants by the consistency of their within-person stress effect, plus the trajectory features. Each feature node connects to a hub node of its signal, the hubs are fully connected, and two GATv2 layers (width 64, four heads) are followed by mean and max pooling and a two-layer head. The **recording graph** links each of the person’s windows to its 10 nearest neighbors in the encoder’s embedding space and to the two preceding and two following windows; two GraphSAGE or GATv2 layers update the window representations, and each window attends to a rest prototype (the mean of the person’s calibration windows), a stress prototype (with no stress label available, a learned offset from the rest prototype) and two learned population nodes. The **decision cut** is either a small calibration head that reads the percentiles of the person’s scores and returns an offset and temperature, or one of the label-free cuts of Section 3.3.

The recording model is trained episodically, each step simulating a new user from a training participant’s calibration windows and a random crop of the context. Three seeds are trained and their logits averaged. Validation chooses, per fold, among about 160 combinations of network variant, cut and smoothing.

#### Implementation details

Features entered the bank if the sign of their within-person effect (mean over stress windows minus mean over rest windows of the calibrated feature) agreed in at least 85% of the training participants; they were ranked by the absolute median effect. The window encoder (dropout 0.2) was pre-trained on windows with binary cross-entropy, AdamW (learning rate 10^−3^, weight decay 10^−4^, batch 256), an exponential moving average of the weights (0.99) and early stopping on validation loss (at most 60 epochs, patience 10). The recording model (dropout 0.3) was trained with AdamW (learning rate 10^−3^, weight decay 10^−3^; 10^−4^ for the encoder when it was fine-tuned jointly) for at most 150 epochs, evaluated every 5 with patience 40; its loss was the class-weighted binary cross-entropy of the two head outputs (with and without calibration information) plus 0.5 times that of the recording-graph score before the head, over all windows of the training episode; each episode used a random contiguous crop of 60% to 100% of the context, with 0% to 70% of the stress windows dropped. The window encoder has 43.5k to 53.1k parameters (K = 50 to 100). The label-free cuts are defined on the person’s logits z: the two-means cut places the threshold at the midpoint of the two cluster centers; the Gaussian-mixture cut fits two Gaussians to z and returns the posterior of the higher-mean component; the rest-percentile cut places the threshold at the 80th, 90th or 95th percentile of the person’s calibration logits. The full feature inventory, the preprocessing (filtering, resampling, beat detection and exclusion rules), the search spaces, package versions and seeds are given with the code.

### 3.5. Personalized and Population Versions of Each Model Family

For each family we compared a personalized and a population version (Table 2).

- **Graph model.** Personalized: PAMG-AT-P as chosen by validation. Population: the same window encoder trained on calibration scaling only, without the recording graph, re-centering or per-person cut, at the fixed 0.5 threshold.
- **Logistic regression, LightGBM [44] and XGBoost [45].** Personalized: the base model on every normalization available to PAMG-AT-P, with or without trajectory features, followed by every label-free cut and smoothing option, chosen on validation among about 540 combinations per fold (480 to 540 on WESAD), against about 160 for PAMG-AT-P, so the classical side had the larger search budget. On both sides, the candidate with the highest mean validation balanced accuracy was chosen in each fold, with ties broken by validation AUROC and then by the simpler chain; the rule does not correct for the number of candidates. A larger candidate set gives more chances to fit validation noise, which can raise a side’s validation score without raising its test score. As a safeguard, a second rule averaged the probabilities of the five validation-best candidates on each side; it was registered for the locked test and gave the same conclusion as the first (Section 4.3). Population: the calibration-scaled bank features without trajectory features, re-centering or cut, at the fixed 0.5 threshold. Population versions also use the participant’s own rest calibration (Section 3.2); they are population models in that they use nothing from the participant’s session beyond that segment.
- **Classical, validation-chosen.** The single classical candidate (any family) chosen by the same validation rule as PAMG-AT-P; this is the primary comparator for the graph model.

**Table 2.** Information available to each version for a new user.

| Version | Calibration-scaled features | Trajectory features | Re-centering on the session | Per-person cut | Stress label of the user |
|---|---|---|---|---|---|
| Personalized (all families) | yes | chosen on validation | chosen on validation | chosen on validation | none |
| Population (all families) | yes | no | no | no (0.5) | none |
| Clock | no (elapsed time only) | no | no | no | none |

### 3.6. Development and the Pre-Registered Locked Test

#### Development

PAMG-AT-P and the classical pipelines were developed on the PhysioNet, Stress-Predict and WESAD data. An earlier run on the PhysioNet sessions, specified in advance before PAMG-AT-P was built, compared the feature-graph encoder alone with a validation-selected classical classifier and with two graph ablations (shuffled graph, no message passing); its results are given in Section 4.4. Three modes were run. In the offline mode, the whole unlabeled session (the context of Section 3.2) is available. In the online mode, each window is processed with only the calibration segment and the windows that ended before it: re-centering uses trailing statistics, smoothing a trailing median, and the two-means cut only past scores. No model is retrained online: the models are fitted once per fold, and for a new window only the trailing statistics and past scores are updated; in PAMG-AT-P, the recording graph links the new window only to earlier windows, and the learned calibration head is not used. We did not measure inference time or memory. In the few-shot protocol, the context starts after the first stress stage; D is the labeled shot budget, the seconds of the first stress stage whose labels are given to the model, and at D = 0 no label is used. The windows of the first stress stage are never scored and never part of the context, so all budgets are scored on identical windows. The offline mode with all features is the main development result; the online and few-shot modes are reported in Section 4.8. No-accelerometer controls will be released with the code upon publication. Development results are exploratory and unadjusted for multiplicity; the confirmatory tests of this study are the three registered questions of the locked test.

#### Locked test

The test on EmoPairCompete was specified in a pre-registration frozen on 6 October 2026, before any feature or model output existed on that dataset. The pre-registration was not lodged with an external registry. It was frozen in a time-stamped registration log that recorded the SHA-256 of the pre-registration, of its four amendments (all made the same day, before the run) and of every code file before the job started; the log, the pre-registration and the hashed files will be released with the code upon publication (https://github.com/osmyildiz/label-free-stress-personalization), so that the code that ran can be checked byte for byte. Because all teams of a session competed at the same time, the split was leave-one-session-out. The primary mode was the few-shot protocol at D = 0 s without accelerometer features: each person is calibrated on the first rest phase, the first puzzle round is held back from both scoring and adaptation, and every later window is scored (7635 windows); no label of the test participant is used. Three questions were tested at α = 0.05: Q1, PAMG-AT-P against the population LightGBM; Q2, PAMG-AT-P against the classical pipeline chosen by the same validation rule (and, as a second rule, the averages of the five validation-best candidates on each side); Q3, PAMG-AT-P against the same system without the recording graph and median smoothing. The verdict sentences were written before the run. The three questions were each tested at α = 0.05 without a multiplicity correction, as registered; because they address different claims, we did not treat them as one family, and Section 4.3 adds a Holm adjustment over the three as a sensitivity analysis. An independent registry such as the Open Science Framework (OSF) would have given an external time stamp; we did not use one.

The EmoPairCompete column of the personalization comparison (Section 4.1) is post-hoc but uses only systems of the registered run; logistic regression has no personalized registered system there and is not reported.

### 3.7. Comparison with Published Methods

To compare the graph model with published systems, and not only with classical pipelines we built, we ran four recent wrist stress methods with public code inside the same evaluation: iso-HR [22], ActStress-Bench [23], TimePatch-SSL [24] and VIAStress [25]. The comparison used the three development datasets; EmoPairCompete was not reopened. It is a comparative re-evaluation under a common split, not a ranking of the published methods: the systems differ in features, personal inputs and training conditions, and the comparison does not isolate the architecture from these. ActStress-Bench is an anonymous artifact under review, and iso-HR is an evaluation study whose predictors are standard classifiers; we call all four published methods for brevity.

Each method’s code was imported unchanged, and its features, models and settings were kept. Only the evaluation was ours: the same folds and validation participants, training on the training participants only, our labels, and a prediction for every scored window of Section 3.2. Each scored window was predicted from a window of the method’s native length that ends where the scored 10-s window ends.

- **iso-HR.** Eight features over 64-s windows: SCR count, phasic area, mean and maximum SCR amplitude, and the slopes of tonic EDA, phasic EDA, skin temperature and heart rate. As in the original code, EDA was decomposed with cvxEDA [46] over the whole session. The four published predictors were a training-free SCR-count rule, logistic regression, gradient boosting, and logistic regression with correlation alignment (CORAL) [47]. For CORAL, the target domain was the person’s own unlabeled context, the within-dataset counterpart of the unlabeled target corpus in the original. The paper’s heart-rate-matched analysis subsamples windows to remove a confound; it is an evaluation analysis, not a predictor, and was not run.
- **ActStress-Bench.** 34 wrist statistics over 30-s windows, with logistic regression, random forest, gradient boosting and XGBoost, plus three fusion networks (a small convolutional neural network (CNN), InceptionTime [48] and a small Transformer) on raw acceleration, BVP, EDA and temperature. The activity-conditioned arms were not run, because they need activity labels. The deep arms used one seed instead of three. The artifact has no Stress-Predict loader, so we read that dataset with the artifact’s own E4 reader.
- **TimePatch-SSL.** A time-patch Transformer on raw BVP, EDA and temperature resampled to 4 Hz, over 30-s and 60-s windows. It is pretrained with a contrastive self-supervised loss and then fine-tuned. We used the authors’ selected settings, which they tuned on the full WESAD and Stress-Predict datasets; because those datasets include our test participants, this favors the method. Validation chose the window length and the encoder: the published hierarchical encoder or the standard encoder that the authors’ code also provides.
- **VIAStress.** A variational instance-adaptive network on 30-s windows of wrist BVP (64 Hz, with a map of detected pulse peaks) and EDA (4 Hz), preprocessed with the authors’ neurokit2 calls. Two variational autoencoders, one per signal, are pretrained and then trained jointly with the classifier under the authors’ losses, including a supervised contrastive term, and their WESAD settings; the release has no settings for PhysioNet or Stress-Predict, so the WESAD settings were used there without tuning. The authors’ training scripts read fixed files, so their fold loops were re-stated around the released functions, with the authors’ epoch rule (validation macro-F1). The authors filter each whole condition segment, whose boundaries come from the labels; we filtered the 150 s that end at the scored window, so that no later sample is used. The deep model used one seed.

Where a method has several published variants, validation chose among them by the rule used for our models. Each method was scored with two decision rules: its own (probability ≥ 0.5) and the label-free smoothing and cut chain of Section 3.3, chosen on validation. The second rule gives the published methods the same per-person cut that our models use. Because the training labels and windows came from our protocol, every result is that of the method’s predictors under our evaluation, not a reproduction of the published numbers. The full list of deviations for each method is released with the code.

No test label entered any fit or choice. Before scoring, the predicted windows, labels and validation participants of every fold were checked against those of our classical pipelines, and the test participant’s labels were read only after all predictions were frozen. The decision rule was written before the methods were run. For each method, its better decision rule on the test participants was used, which favors the method. The primary set was the 64 wrist participants of PhysioNet and Stress-Predict pooled, and WESAD was reported separately. On WESAD, PAMG-AT-P used the chest and wrist signals of Section 3.1, whereas the four published methods used the wrist E4 signals only, as in their releases; the WESAD comparison therefore favors PAMG-AT-P in sensor access, and the wrist pool is the comparison in which all systems had the same sensor. A method counted as exceeded when the lower bound of the paired 95% CI of PAMG-AT-P minus the method was above zero.

The graph system in the comparison was chosen on validation participants alone. Among PAMG-AT-P, its ablation without the window encoder and a related recording model, validation chose PAMG-AT-P. Before the comparison, PAMG-AT-P was retrained from its frozen code. On the wrist participants, the retrained model differed from the run of Section 4.1 by +0.2 points (95% CI −1.1 to +1.4); on WESAD, by −2.1 points (95% CI −4.6 to −0.1). Training on a graphics processing unit (GPU) is not bitwise deterministic, and we did not trace the WESAD difference further. The comparison uses the run of Section 4.1, so the graph model has one set of numbers throughout the paper; Section 4.5 also gives the WESAD comparison against the retrained run.

### 3.8. Statistics

The participant is the unit of every summary and test. Seeds are averaged first, giving one score per participant and system. The metric is balanced accuracy on the participant’s scored windows, averaged over participants. Paired differences are reported with a 95% percentile bootstrap interval over participants (10,000 resamples) and the two-sided Wilcoxon signed-rank test with Pratt’s handling of zeros. The two address different quantities: the interval concerns the mean difference, the Wilcoxon test the signed ranks (roughly, the median difference), so they can disagree when a few participants carry large differences.

### 3.9. Analyses Added After Review

The following analyses were added after an internal review of the manuscript. They are exploratory; each rule was written to the project log before its result was computed. On EmoPairCompete, they reuse the outputs of the registered run or rerun its frozen code, and they are not confirmatory tests.

- **Components.** The personal inputs were split into four components: session re-centering (R), trajectory features (T), median smoothing (S) and the per-person cut (K). For each fold, the validation selection of the classical pipeline (Section 3.5) was repeated inside a restricted candidate set, either with one component added to the population pipeline or with one component removed from the full pipeline, so no component was chosen on test participants.
- **Stronger population baselines.** B1 is the population pipeline with trajectory features and smoothing, chosen on validation participants, at the 0.5 threshold. B2 adds a global threshold: a logit offset from −2 to +2 (12 values and zero) chosen on validation participants. Neither uses the test participant’s session.
- **Mechanism.** For each participant, the balanced accuracy at the oracle threshold, chosen on that participant’s own labels, was computed as a diagnostic upper bound and never used for selection. The threshold gap of the population classical model is its oracle balanced accuracy minus its balanced accuracy at 0.5; its Spearman correlation with the personalization gain was computed with a participant-bootstrap interval.
- **Graph components.** A new run trained the full model and two ablations together: without the recording graph and median smoothing (as in Q3), and without the recording graph but with smoothing. The window encoder was also compared with a multilayer perceptron (MLP) on the same inputs, trained the same way.
- **Online, few-shot and amount of unlabeled data.** The modes of Section 3.6 are reported. The frozen classical pipeline was also rerun with re-centering statistics and label-free cuts estimated from only the first fraction f ∈ {0.10, 0.25, 0.50} of each participant’s context (at least five windows), with predictions for all scored windows; validation participants received the same f.
- **Further metrics and equivalence.** Sensitivity, specificity, macro F1, AUROC, the area under the precision–recall curve (AUPRC), the Matthews correlation coefficient (MCC), Brier score, expected calibration error (ECE; 10 bins) and calibration intercept and slope were computed per participant. For the graph model minus the classical pipeline, two one-sided tests used a ±3-point margin, fixed before computing, with 90% participant-bootstrap intervals.
- **Session dependence on EmoPairCompete.** Participants of one session competed at the same time, so their results may be correlated. The registered session-cluster bootstrap is reported next to the participant bootstrap, with each of the six sessions left out in turn.

### 3.10. Use of Generative AI

Claude (Opus 5.5, Anthropic) assisted with writing and running the analysis code, with literature searches and with drafting the pre-registration, and Codex (GPT-6.2, OpenAI) with reviewing the code and the analysis plan. No generative model was a compared system, and none produced data, labels or predictions. The authors reviewed the code and the results.

## 4. Results

### 4.1. Personalization across Four Datasets and Four Model Families

Table 3 gives mean per-participant balanced accuracy for each model family, personalized and population, and Table 4 the paired differences. The mean gain was positive in all evaluated model–dataset combinations; its 95% CI excluded zero for every family on PhysioNet, Stress-Predict and EmoPairCompete and for none on WESAD. For logistic regression the gain was +9.9 points (95% CI +5.7 to +14.3; p = 6.3 × 10 ^−5^) on PhysioNet and +10.3 points (95% CI +7.2 to +13.4; p = 1.0 × 10^−6^) on Stress-Predict; for LightGBM, +10.6 points (95% CI +5.7 to +15.3; p = 9.9 × 10^−5^) and +8.1 points (95% CI +5.1 to +11.2; p = 1.1 × 10^−5^). For the graph model it was +5.5 points (95% CI +0.6 to +10.5; p = 0.067) on PhysioNet and +6.8 points (95% CI +4.1 to +9.4; p = 4.2 × 10 ^−5^) on Stress-Predict. On WESAD, where the classical population models already reached 88.3–91.7%, the gains were smaller and not resolved: +5.5, +3.4, +3.3 and +5.6 points for logistic regression, LightGBM, XGBoost and the graph model. On EmoPairCompete the gains were +11.4 points for LightGBM and +6.9 for the graph model. For the graph model on PhysioNet, the bootstrap interval of the mean excluded zero while the Wilcoxon p was above 0.05; the two address different quantities (Section 3.8). The clock reached 61.5% on PhysioNet, 70.6% on Stress-Predict, 87.1% on WESAD and 51.4% on EmoPairCompete (Table 3): on Stress-Predict and WESAD, the protocol order alone separates much of stress from rest, so accuracies there partly reflect the schedule (Section 5.5).

**Table 3.** Mean per-participant balanced accuracy (%). Development datasets: offline mode, all features ^a^. EmoPairCompete: pre-registered primary mode, no label of the test participant, no accelerometer.

| Model | Variant | PhysioNet (n = 30) | Stress-Predict (n = 34) | WESAD (n = 15) | EmoPairCompete (n = 26) |
|---|---|---|---|---|---|
| Graph model (PAMG-AT-P) | personalized | 79.4 | 74.0 | 94.3 | 73.5 |
| Graph model (PAMG-AT-P) | population | 73.9 | 67.2 | 88.7 | 66.6 |
| Logistic regression | personalized | 78.5 | 72.6 | 95.3 | n/a<sup>b</sup> |
| Logistic regression | population | 68.6 | 62.3 | 89.7 | 65.1 |
| LightGBM | personalized | 80.3 | 71.4 | 91.7 | 74.1 |
| LightGBM | population | 69.7 | 63.3 | 88.3 | 62.7 |
| XGBoost | personalized | 79.2 | 71.1 | 95.0 | n/a |
| XGBoost | population | 69.7 | 62.9 | 91.7 | n/a |
| Classical, validation-chosen | personalized | 77.7 | 72.4 | 95.8 | 73.5 |
| Clock (elapsed time only) | control | 61.5 | 70.6 | 87.1 | 51.4 |

<sup>a</sup> Development modes and the locked-test mode differ, so columns are not comparable with each other. <sup>b</sup> Not a registered system of the locked test. Clock: logistic regression on elapsed time only (Section 3.2). n/a: XGBoost was not run in the locked test.

**Table 4.** Paired differences in mean per-participant balanced accuracy (points): mean [95% bootstrap CI]; two-sided Pratt-Wilcoxon p. Post-hoc, exploratory; bootstrap seed 20261111, so EmoPairCompete intervals can differ in the first decimal from the registered intervals in Table 5.

| Comparison | PhysioNet | Stress-Predict | WESAD | EmoPairCompete |
|---|---|---|---|---|
| Graph model: personalized − population | +5.5 [+0.6, +10.5]; 0.067 | +6.8 [+4.1, +9.4]; 4.2 × 10<sup>−5</sup> | +5.6 [−0.3, +13.6]; 0.17 | +6.9 [+2.5, +11.7]; 0.019 |
| Logistic regression: personalized − population | +9.9 [+5.7, +14.3]; 6.3 × 10<sup>−5</sup> | +10.3 [+7.2, +13.4]; 1.0 × 10<sup>−6</sup> | +5.5 [−0.9, +13.8]; 0.15 | n/a |
| LightGBM: personalized − population | +10.6 [+5.7, +15.3]; 9.9 × 10<sup>−5</sup> | +8.1 [+5.1, +11.2]; 1.1 × 10<sup>−5</sup> | +3.4 [−1.4, +9.3]; 1 | +11.4 [+6.6, +16.0]; 1.4 × 10<sup>−4</sup> |
| XGBoost: personalized − population | +9.5 [+4.9, +14.0]; 3.8 × 10<sup>−4</sup> | +8.2 [+5.0, +11.6]; 2.1 × 10<sup>−5</sup> | +3.3 [−1.0, +9.4]; 0.24 | n/a |
| Graph − classical, same information | +1.7 [−4.0, +7.7]; 0.95 | +1.6 [−1.4, +4.9]; 0.77 | −1.6 [−6.4, +2.7]; 0.58 | +0.0 [−3.8, +3.4]; 0.53 |
| Graph − population LightGBM | +9.7 [+4.4, +15.0]; 0.0024 | +10.7 [+7.9, +13.4]; 8.1 × 10<sup>−9</sup> | +6.0 [+0.4, +13.4]; 0.054 | +10.9 [+5.6, +15.8]; 3.6 × 10<sup>−4</sup> |

Figure 3 shows the same differences participant by participant. Most participants gained on PhysioNet, Stress-Predict and EmoPairCompete; on WESAD, 7 or 8 of the 15 participants, depending on the family, had the same score in both versions.

**Figure 3.**
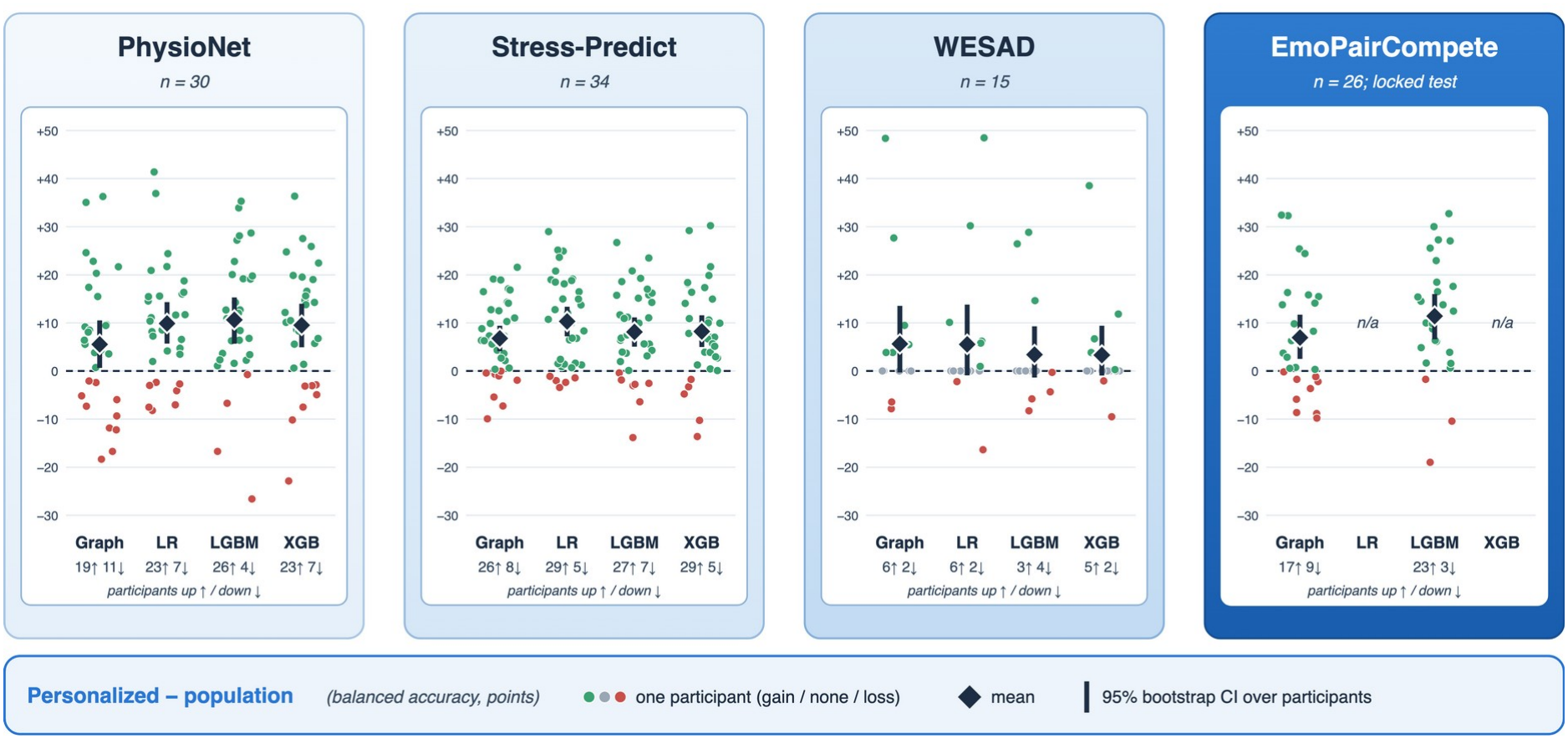
Per-participant gain from personalization: personalized minus population balanced accuracy, in points, for each dataset and model family. Each dot is one participant (green: gain; gray: no change; red: loss); the diamond is the mean and the bar the 95% bootstrap interval over participants (the values of Table 4). Counts under each column give the participants who gained (↑) and lost (↓). On EmoPairCompete, logistic regression and XGBoost had no personalized system in the registered run (n/a).

### 4.2. Graph Model versus Classical Pipelines Given the Same Information

Given the same personal inputs, the graph model was not more accurate than the classical pipeline chosen by the same validation rule on any dataset: +1.7 points (95% CI −4.0 to +7.7; p = 0.95) on PhysioNet, +1.6 points (95% CI −1.4 to +4.9; p = 0.77) on Stress-Predict and −1.6 points (95% CI −6.4 to +2.7; p = 0.58) on WESAD (Table 4). Equivalence was not shown either (Section 4.9), so differences of a few points cannot be excluded. The best personalized system varied by dataset (Table 3), and the spread among personalized systems was 0.6 to 4.1 points per dataset, smaller than any personalization gain on PhysioNet, Stress-Predict and EmoPairCompete.

### 4.3. Pre-Registered Locked Test

The locked run completed on all 26 participants with identical scored windows on both sides and no failed units (Table 5). The clock reached 51.4%, so elapsed time carried almost no label information in this protocol.

**Table 5.**
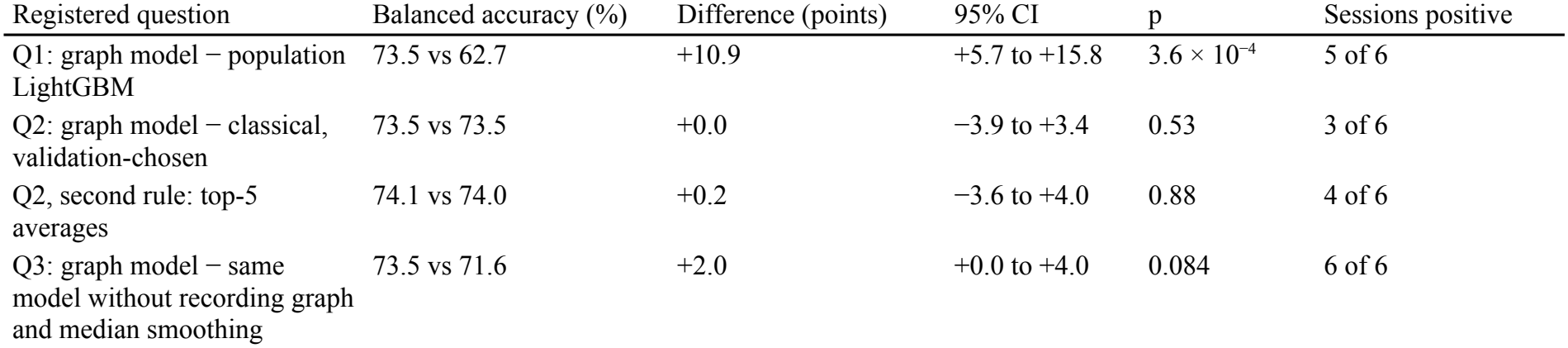
Locked test on EmoPairCompete, primary mode (n = 26), as produced by the registered summary script. CI: participant bootstrap, seed 20261006; sessions positive: number of the six session means that favor the graph model.

The Q3 interval to two decimals is 0.01 to 4.00 (registered seed and method). Session-cluster bootstrap (registered): Q1 4.0 to 18.1, Q2 −2.2 to 2.7, Q3 1.0 to 3.4.

#### Q1 holds

PAMG-AT-P, which used only a new user’s first rest phase and the unlabeled rest of the session, reached 73.5%, against 62.7% for the population LightGBM (+10.9 points, 95% CI 5.7 to 15.8; p = 3.6 × 10^−4^). The difference was positive in five of six sessions, its session-cluster interval was 4.0 to 18.1, and with any one session left out it stayed between +6.9 (95% CI 1.3 to 12.0) and +12.6 points (post-hoc), so it did not rest on one session. Six sessions give limited independent evidence, so the wider session-cluster interval is the more conservative reading; the result shows robustness across the observed sessions, not generalization to other settings or populations. A LightGBM given the same personal inputs reached 74.1%, so the margin reflects personalization rather than the graph model.

#### Q2 does not hold

PAMG-AT-P was not more accurate than the classical pipeline chosen by the same validation rule (73.5% vs. 73.5%; 95% CI −3.9 to +3.4; p = 0.53), and the averages of the five validation-best candidates gave 74.1% vs. 74.0%. Differences of up to about 4 points in either direction cannot be excluded; with any one session left out, the difference stayed between −0.8 and +1.5 points, every interval including zero.

#### Q3 does not hold

Removing the recording graph, together with median smoothing, lowered balanced accuracy by 2.0 points (95% CI 0.01 to 4.00; p = 0.084), positive in all six sessions (session-cluster interval 1.0 to 3.4) but below the registered criterion, which was the Wilcoxon test. With one session left out, the difference ranged from +1.7 to +2.7, and its lower bound fell below zero in four of the six cases. A Holm adjustment over the three questions (sensitivity analysis) gave p = 0.0011 for Q1, 0.53 for Q2 and 0.17 for Q3, so no verdict changed. The Q3 difference is therefore not statistically established.

### 4.4. Graph Components

Two further results bear on the graph structure. In an earlier run on the PhysioNet sessions, specified in advance before PAMG-AT-P existed, the feature-graph encoder did not differ from a validation-selected classical classifier (69.5% vs. 70.0%; p = 0.67), and neither shuffling its graph (−1.1 points, p = 0.37) nor removing message passing (+0.3 points, p = 0.42) changed its accuracy. On the locked test, the recording graph, together with median smoothing, gave the +2.0-point difference of Q3. The analyses added after review separate these parts (Section 3.9). In a new run with all three arms, the recording graph alone (full model minus the arm without it, smoothing kept) contributed +0.6 points (95% CI −1.1 to +2.3) on PhysioNet, +1.0 (−0.9 to +3.1) on Stress-Predict, +2.4 (−0.1 to +6.0) on WESAD and +2.7 (+0.7 to +5.2) on EmoPairCompete; smoothing alone contributed +1.3 (−0.2 to +2.6), +2.6 (+1.2 to +4.0), −1.5 (−5.0 to +1.0) and −0.6 (−3.3 to +1.5). The rerun of the full model is not bit-identical to the saved one (GPU nondeterminism; means within 0.6 points), so all three arms are taken from the rerun. The recording graph thus had a resolved effect only on EmoPairCompete, and smoothing only on Stress-Predict. An MLP on the same inputs, trained the same way and 8 to 13 times smaller than the window encoder (3.3k to 6.5k parameters), was not less accurate: PAMG-AT-P minus MLP was −4.0 (−8.5 to +0.2) on PhysioNet, −0.7 (−3.5 to +2.2) on Stress-Predict and −1.5 (−4.6 to +1.3) on WESAD. Because the smaller encoder was already at least as accurate, a parameter-matched MLP was not run. Nearest-neighbor edges, temporal edges and the stress prototype were not ablated separately. The feature graph added nothing detectable over a simple encoder, and the recording graph added a small, dataset-dependent amount.

### 4.5. Comparison with Published Methods

On the 64 wrist participants, PAMG-AT-P reached 76.5%. The better decision rule of each published method reached 65.1% for iso-HR, 66.4% for ActStress-Bench, 52.8% for TimePatch-SSL, and 71.0% for VIAStress (Table 6). The paired differences were +11.4 points (95% CI +8.2 to +15.0; p = 1.2 × 10^−8^) against iso-HR, +10.1 points (95% CI +5.8 to +14.3; p = 1.7 × 10^−5^) against ActStress-Bench, +23.7 points (95% CI +19.3 to +28.3; p = 5.6 × 10^−11^) against TimePatch-SSL and +5.5 points (95% CI +2.3 to +8.9; p = 8.5 × 10^−4^) against VIAStress (Table 7). All four lower bounds were above zero, and the direction held on PhysioNet and Stress-Predict separately. Against TimePatch-SSL restricted to its published hierarchical encoder, the difference was +24.4 points (95% CI +19.7 to +29.0).

**Table 6.** Mean per-participant balanced accuracy (%) of PAMG-AT-P and four published methods run in the same split (development datasets, offline mode). The wrist pool combines PhysioNet and Stress-Predict.

| Method | Decision rule | PhysioNet (n = 30) | Stress-Predict (n = 34) | Wrist pool (n = 64) | WESAD (n = 15) |
|---|---|---|---|---|---|
| PAMG-AT-P (this study) | label-free cut chosen on validation | 79.4 | 74.0 | 76.5 | 94.3 |
| iso-HR | published rule | 64.1 | 58.1 | 60.9 | 84.0 |
| iso-HR | label-free cut chain<sup>a</sup> | 65.2 | 65.0 | 65.1 | 92.0 |
| ActStress-Bench | published rule | 62.4 | 60.6 | 61.4 | 76.2 |
| ActStress-Bench | label-free cut chain<sup>a</sup> | 71.2 | 62.2 | 66.4 | 79.8 |
| TimePatch-SSL | published rule | 53.6 | 51.6 | 52.5 | 77.2 |
| TimePatch-SSL | label-free cut chain<sup>a</sup> | 52.3 | 53.2 | 52.8 | 84.5 |
| VIAStress | published rule | 63.5 | 62.5 | 62.9 | 88.7 |
| VIAStress | label-free cut chain<sup>a</sup> | 72.4 | 69.8 | 71.0 | 91.1 |

<sup>a</sup> The method’s scores passed through the label-free smoothing and per-person cut of Section 3.3, chosen on validation participants.

**Table 7.** Paired differences, PAMG-AT-P minus each published method’s better decision rule on the test participants, chosen separately in each column (points): mean [95% bootstrap CI]; two-sided Pratt-Wilcoxon p. Bootstrap seed 20261111.

| PAMG-AT-P minus | Wrist pool (n = 64) | PhysioNet (n = 30) | Stress-Predict (n = 34) | WESAD (n = 15) |
|---|---|---|---|---|
| iso-HR | +11.4 [+8.2, +15.0]; 1.2 × 10<sup>−8</sup> | +14.2 [+8.3, +20.6]; 6.3 × 10<sup>−5</sup> | +9.0 [+5.9, +12.3]; 2.5 × 10<sup>−6</sup> | +2.3 [−2.0, +7.0]; 0.47 |
| PAMG-AT-P minus | Wrist pool (n = 64) | PhysioNet (n = 30) | Stress-Predict (n = 34) | WESAD (n = 15) |
| ActStress-Bench | +10.1 [+5.8, +14.3]; 1.7 × 10<sup>−5</sup> | +8.2 [+0.9, +15.3]; 0.028 | +11.8 [+7.2, +16.7]; 5.6 × 10<sup>−5</sup> | +14.5 [+7.3, +22.4]; 0.0096 |
| TimePatch-SSL | +23.7 [+19.3, +28.3]; 5.6 × 10<sup>−11</sup> | +25.8 [+19.9, +31.5]; 6.6 × 10<sup>−6</sup> | +20.8 [+16.1, +25.6]; 6.4 × 10<sup>−9</sup> | +9.7 [+3.3, +16.4]; 0.011 |
| VIAStress | +5.5 [+2.3, +8.9]; 8.5 × 10<sup>−4</sup> | +7.0 [+1.1, +12.8]; 0.017 | +4.2 [+0.9, +7.6]; 0.021 | +3.2 [−4.2, +12.0]; 0.42 |

On WESAD, a sensor-asymmetric comparison in which PAMG-AT-P also had the chest signals, it exceeded ActStress-Bench by +14.5 points (95% CI +7.3 to +22.4; p = 0.0096) and TimePatch-SSL by +9.7 points (95% CI +3.3 to +16.4; p = 0.011). It did not differ detectably from iso-HR, whose label-free cut chain reached 92.0% (difference +2.3 points (95% CI −2.0 to +7.0; p = 0.47)), or from VIAStress, at 91.1% (difference +3.2 points (95% CI −4.2 to +12.0; p = 0.42)). Against the retrained graph model, the WESAD differences were +0.2 points (95% CI −3.3 to +3.8) for iso-HR, +12.5 points (95% CI +5.3 to +20.3) for ActStress-Bench, +7.7 points (95% CI +1.8 to +14.0) for TimePatch-SSL and +1.1 points (95% CI −7.9 to +10.5) for VIAStress, so no conclusion changed.

The label-free cut chain changed the published methods’ accuracy on the wrist pool by +0.3 to +8.1 points relative to their own rules. The classical pipeline chosen by the same validation rule as the graph model reached 74.9% on the wrist participants (Table 3), also above every published method.

### 4.6. Which Personalization Components Carry the Gain

Table 8 splits the gain of the personalized classical pipeline. Added alone to the population pipeline, session re-centering and the per-person cut gave the largest gains: re-centering +3.7 points (95% CI 0.8 to 6.7) on PhysioNet and +5.2 (2.6 to 7.7) on Stress-Predict, and the cut +4.1 (1.2 to 7.3), +3.1 (1.2 to 5.1) and, on EmoPairCompete, +2.8 (0.1 to 6.0). Removed one at a time from the full pipeline, most components cost nothing resolvable, because the remaining ones substitute for them: each moves the person’s scores relative to the threshold. The exceptions were trajectory features on Stress-Predict (+5.2, 1.8 to 8.8) and the per-person cut on WESAD (+3.0, 0.3 to 6.1); on PhysioNet, removing trajectory features raised accuracy (−3.0, −5.5 to −0.9), and on Stress-Predict removing the cut did (−2.3, −4.3 to −0.5). The gain therefore belongs to the combined pipeline, not to one component.

**Table 8.**
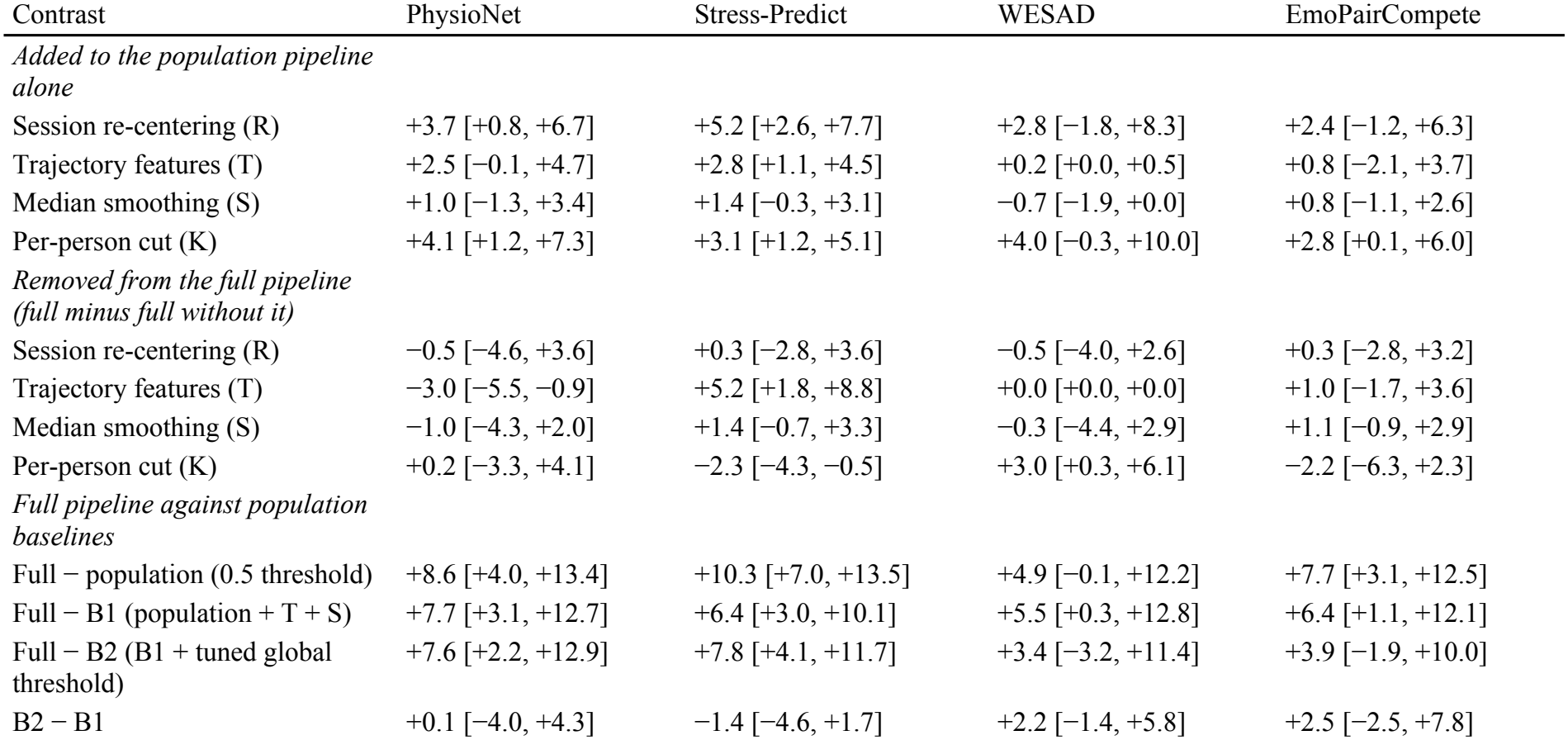
Components of the personalized classical pipeline and stronger population baselines: differences in mean per-participant balanced accuracy (points), mean [95% participant-bootstrap CI]. Each arm was chosen on validation participants inside its restricted candidate set. EmoPairCompete: locked primary mode, post-hoc.

Against B1, the population pipeline with trajectory features and smoothing, the full pipeline remained above on all four datasets. Against B2, which adds a global threshold tuned on validation participants, it remained above on PhysioNet (+7.6, 2.2 to 12.9) and Stress-Predict (+7.8, 4.1 to 11.7), but the difference was not resolved on WESAD (+3.4, −3.2 to 11.4) or EmoPairCompete (+3.9, −1.9 to 10.0). The tuned threshold itself added little over B1 (−1.4 to +2.5 points, every interval including zero), although validation chose a nonzero offset in 94 of 105 folds. On EmoPairCompete, part of the locked-test margin over the population LightGBM is therefore reachable by a population model with a tuned threshold, trajectory features and smoothing.

### 4.7. Why Personalization Helps

The threshold gap of the population classical model (oracle minus 0.5-threshold balanced accuracy) was 9.2 points on PhysioNet, 5.6 on Stress-Predict, 6.5 on WESAD and 5.7 on EmoPairCompete. Participants with larger gaps gained more from personalization (Spearman ρ: PhysioNet +0.58, 95% CI 0.24 to 0.82; Stress-Predict +0.45, 0.08 to 0.73; WESAD +0.63, 0.14 to 0.92; EmoPairCompete +0.23, −0.20 to 0.61). Personalization also raised the oracle balanced accuracy itself, by 7.4, 9.4, 4.1 and 11.4 points, which no threshold can do: re-centering and trajectory features also improved the within-person ranking of windows. The gain therefore has two sources, threshold alignment and ranking. On Stress-Predict, WESAD and EmoPairCompete, the personalization gain was larger than the whole threshold gap of the population model, so ranking carried a large share there; on PhysioNet, the gain was 87% of the gap.

Personalization improved decisions, not probability calibration. The personalized classical pipeline had a median calibration slope of 1.5 to 2.8 on the development datasets, against 0.8 to 1.4 for the population model, and on PhysioNet its expected calibration error was 0.26 against 0.16 (Table A1). A system that needs calibrated probabilities would need a separate recalibration step.

### 4.8. Online, Few-Shot and the Amount of Unlabeled Data

Table 9 compares the modes. Online, with only the rest segment and the windows already observed, PAMG-AT-P reached 76.3% on PhysioNet, 72.8% on Stress-Predict and 83.8% on WESAD, and did not differ from the classical pipeline (+0.4, −2.6 to +3.2; −0.1, −2.1 to +2.0; −0.5, −11.2 to +9.6). The population versions use nothing from the session beyond the rest segment, so their offline accuracy also holds online. Online, the classical pipeline kept most of its offline gain on PhysioNet and Stress-Predict (PAMG-AT-P kept less than half of it on PhysioNet), but on WESAD both personalized systems fell below the population models and below the clock (87.1%); PAMG-AT-P dropped from 94.3% offline to 83.8% online. Online is the setting a wearable device would use, so these results show that the approach is not yet consistently suitable for real-time use. In the few-shot protocol at D = 0, the personalized classical pipeline exceeded the population LightGBM by +5.1 points (0.6 to 9.4) on PhysioNet and +8.6 (4.9 to 12.0) on Stress-Predict. As a labeled reference, 30 to 120 s of labeled stress changed PAMG-AT-P to 82.8–83.3% on PhysioNet (81.1% at D = 0) and 71.2–72.7% on Stress-Predict (72.0%), so labels of the new user added at most about 2 points.

**Table 9.** Mean per-participant balanced accuracy (%) by mode. Online: rest segment and past windows only. Few-shot, D = 0: context after the first stress stage, no label of the test participant. Offline: whole unlabeled session.

| Mode | System | PhysioNet | Stress-Predict | WESAD | EmoPairCompete<sup>a</sup> |
|---|---|---|---|---|---|
| Online (causal) | PAMG-AT-P | 76.3 | 72.8 | 83.8 | n/a |
| Online (causal) | Classical, validation-chosen | 75.9 | 72.9 | 84.3 | n/a |
| Online (causal) | Clock | 61.5 | 70.6 | 87.1 | n/a |
| Few-shot protocol, D = 0 | PAMG-AT-P | 81.1 | 72.0 | n/a | 73.5 |
| Few-shot protocol, D = 0 | Classical, validation-chosen | 75.5 | 71.9 | n/a | 73.5 |
| Few-shot protocol, D = 0 | Population LightGBM | 70.5 | 63.4 | n/a | 62.7 |
| Few-shot protocol, D = 0 | Clock | 47.2 | 66.9 | n/a | 51.4 |
| Offline | PAMG-AT-P | 79.4 | 74.0 | 94.3 | 75.0 |
| Offline | Classical, validation-chosen | 77.7 | 72.4 | 95.8 | 75.4 |
| Offline | Population LightGBM | 69.7 | 63.3 | 88.3 | 64.4 |
| Offline | Clock | 61.5 | 70.6 | 87.1 | 46.5 |

<sup>a</sup> EmoPairCompete: the few-shot row is the locked primary mode, the values of Tables 3 and 5. The offline row is the secondary, descriptive protocol of the same registered run, which also scores the held-back first puzzle round and uses it as context; because its scored windows differ, its values (75.0% for PAMG-AT-P, 46.5% for the clock) are not comparable with Table 3. The online mode was not run on EmoPairCompete. n/a: not run.

Table 10 limits the session data used for re-centering and the cut. With the first 10% of the session, the personalized classical pipeline stayed above B1 on PhysioNet (+7.1, 1.7 to 12.6) and Stress-Predict (+5.9, 1.7 to 10.0) and did not differ from the whole session (−0.6, −5.8 to +4.6, and −0.6, −3.9 to +2.8). On WESAD and EmoPairCompete, no fraction below the whole session separated from B1, and the first 25% on WESAD (−8.6, −16.2 to −2.4) and the first 50% on EmoPairCompete (−3.4, −7.1 to −0.1) were worse than the whole session. On these two datasets the gain needs most of the session, which an online system does not have.

**Table 10.** Personalized classical pipeline with re-centering and label-free cuts estimated from the first fraction of each participant’s unlabeled session: mean balanced accuracy (%); difference from B1 (points) [95% CI]. Bootstrap seeds differ from Table 8, so intervals can differ in the first decimal.

| Fraction of the session used | PhysioNet | Stress-Predict | WESAD | EmoPairCompete |
|---|---|---|---|---|
| first 10% | 77.1; +7.1 [+1.7, +12.6] | 71.8; +5.9 [+1.7, +10.0] | 91.6; +1.3 [−7.8, +10.7] | 70.5; +3.4 [−1.6, +8.8] |
| first 25% | 80.3; +10.3 [+5.3, +15.5] | 71.1; +5.2 [+2.0, +8.4] | 87.3; −3.0 [−12.6, +6.7] | 71.0; +3.9 [−1.4, +9.8] |
| first 50% | 79.0; +9.0 [+4.0, +14.3] | 72.6; +6.6 [+3.1, +10.2] | 89.6; −0.7 [−5.1, +3.4] | 70.2; +3.1 [−1.9, +8.3] |
| whole session | 77.7; +7.7 [+3.1, +12.7] | 72.4; +6.4 [+2.9, +10.0] | 95.8; +5.5 [+0.4, +13.0] | 73.5; +6.4 [+1.1, +12.1] |
| B1 population baseline (no session data) | 70.0 | 65.9 | 90.3 | 67.1 |

### 4.9. Equivalence and Further Metrics

For the graph model minus the classical pipeline, the 90% intervals were −3.2 to +6.7 points on PhysioNet, −0.9 to +4.3 on Stress-Predict, −5.6 to +2.0 on WESAD and −3.3 to +2.9 on EmoPairCompete, so equivalence within ±3 points was not shown on any dataset; the smallest margins the intervals would fit were 6.7, 4.3, 5.6 and 3.3 points. The results support the absence of detected superiority, not equivalence or non-inferiority. Table A1 gives the further metrics. Both personalized systems were above the population classical model in balanced accuracy, macro F1, AUROC, AUPRC and MCC on PhysioNet, Stress-Predict and EmoPairCompete; on WESAD, the AUPRC of PAMG-AT-P (0.911) was below that of the population model (0.926); the clock matched the AUROC of PAMG-AT-P on Stress-Predict (0.816 vs. 0.815).

## 5. Discussion

### 5.1. The Combined Personalization Pipeline Is the Source of the Gain

In all evaluated model–dataset combinations, the personalized version had the higher mean balanced accuracy, with intervals excluding zero on three datasets, and the size of the gain depended on the dataset more than on the model. The classical gains were smallest on WESAD, where the classical population models already reached 88.3–91.7%, and largest on PhysioNet, Stress-Predict and EmoPairCompete, where the classical population models reached 62.3–69.7%. This fits the error shape described in Section 1: a participant whose windows are ranked well but whose scores sit on the wrong side of a population threshold is helped by anything that moves that person’s scores relative to the threshold. On the locked test, the window encoder on its validation-chosen normalization at the fixed threshold reached 74.1%, and the same encoder on calibration scaling alone 66.6%, which suggests that session re-centering, rather than the decision cut, carried most of the gain there. The component analysis (Section 4.6) qualifies this reading: re-centering and the per-person cut were the strongest single components, but the components substituted for one another, so the gain belongs to the combined pipeline. The oracle analysis (Section 4.7) corrects the offset-only account of Section 1: the gain combined threshold alignment with better within-person ranking, and ranking carried a large share on every dataset except PhysioNet. Against a population model with trajectory features, smoothing and a tuned global threshold, the gain stayed resolved on PhysioNet and Stress-Predict only, so on WESAD and EmoPairCompete part of it is available without adapting to the person. Better decisions did not bring better probabilities: the personalized pipeline was less well calibrated than the population model (Section 4.7), so balanced accuracy and probability reliability should be judged separately in any use that acts on the predicted probability.

### 5.2. The Graph Model Was Competitive, Not Superior

When the classical pipelines received the same personal inputs, the graph model did not differ detectably from them on any of the four datasets, and equivalence within ±3 points could not be shown; the data rule out neither a small advantage nor a small disadvantage of the graph model. An MLP encoder was as accurate as the feature graph, and the recording graph had a resolved effect only on EmoPairCompete (Section 4.4). This agrees with leakage-controlled comparisons in which feature-based models matched or beat deep models [12,20,26]. On the locked test, per-participant AUROC was 0.819 for PAMG-AT-P and 0.798 for the classical pipeline (p = 0.099). The learned calibration head, the part of PAMG-AT-P that a classical pipeline lacks, was chosen by validation in 15 of the 79 development folds; in the other 64, a label-free chain on the encoder scores (median smoothing followed by a two-means, Gaussian-mixture or 0.5 cut) won, and that chain is available to the classical side.

### 5.3. Relation to Published Methods

In this comparative re-evaluation under a common split, the four published methods were less accurate than PAMG-AT-P on the wrist datasets by 5.5 to 23.7 points, and on WESAD, where PAMG-AT-P also had the chest signals, two of them were less accurate. The comparison favored the published methods in three ways: each received our label-free cut chain as a second decision rule, the better of its two rules was chosen on the test participants, and the TimePatch-SSL settings had been tuned on data that include our test participants. Other choices worked against them: fewer training participants than in their own designs, one seed for the deep models, and, for VIAStress, untuned WESAD settings on PhysioNet and Stress-Predict. The margin is not specific to the graph model. The classical pipeline chosen by the same validation rule reached 74.9% on the wrist participants, close to PAMG-AT-P and also above every published method. The cut chain alone moved the published methods by +0.3 to +8.1 points on the wrist pool. We read the remaining margin as coming from what the personalized systems of this study receive and the published methods do not, namely rest calibration, session re-centering and trajectory features; no contrast in this study separates these inputs from differences in features and models. On WESAD, the iso-HR and VIAStress cut chains reached 92.0% and 91.1%, and with 15 participants a difference of a few points between systems above 90% cannot be resolved.

### 5.4. Relation to the Original PAMG-AT Results

The original PAMG-AT study [5] reported window-level accuracy on WESAD alone, with each participant’s features standardized over the whole recording. Calibrating each participant on a rest segment that is never scored lowered the leave-one-subject-out accuracy of its chest model from 97.9% to 88.9% before re-tuning, and five classical classifiers lost 4.0 to 7.4 points. Those earlier numbers are therefore not comparable with the per-participant balanced accuracies reported here and should not be read as evidence that the graph model outperforms classical classifiers.

### 5.5. Limitations

The development datasets were used to design and tune every system, and the locked-test mode was chosen from development results, so only the registered questions on EmoPairCompete are free of selection; the personalization comparisons of Table 4 and the analyses of Sections 4.6 to 4.9 are post-hoc. The locked test transfers the method and the evaluation protocol to a new dataset, with models fitted inside it; it does not test a trained model on an unseen dataset, and cross-dataset generalization (for example, training on PhysioNet and Stress-Predict and testing on another wrist dataset) was not evaluated. The labels are task-phase proxies that differ between datasets, and we did not check them against self-reports; on EmoPairCompete in particular, the locked test measures discrimination between a competitive task and rest, not validated psychological stress, and because the label definitions differ, the evidence pooled across datasets concerns task-versus-rest discrimination under several protocols. The clock was strong on Stress-Predict (70.6%, AUROC 0.816) and WESAD (87.1%), so on these datasets part of the separation follows the protocol order. The main results are offline and transductive: the recording graph, whole-session re-centering and score clustering use windows recorded after the scored one. They describe retrospective adaptation to a completed session; causal online adaptation, which a wearable device needs, is the harder problem, and online personalization lost much of its gain on WESAD (Section 4.8). Identifying a rest period outside the laboratory was not evaluated.

Session dependence on EmoPairCompete was examined with the session-cluster bootstrap and leave-one-session-out analyses, with six sessions only; pair-level analyses were not run. With four validation participants per fold, the configuration chosen by validation can vary between folds. EmoPairCompete phase files were cut at button presses, so no scored window straddles a change of condition; order-based components such as median smoothing gain from this block structure, which may inflate the Q1 margin, although the classical pipelines of Q2 had the same chains. With 15 to 34 participants per dataset, differences of one or two points cannot be resolved. The timing of the pre-registration rests on the registration log and the file hashes, not on an external registry; a hash verifies that a file did not change, not when it was created.

The published methods were run under our windows, labels and folds, with four fewer training participants per fold than their own leave-one-subject-out designs, and with one seed for the deep models; their numbers measure their predictors under our evaluation, not reproductions of their papers. Two closely related personalization methods [8,11] have no public code and were not run. Held-out-participant analyses on the PhysioNet dataset [12,49] were also not run; the comparison covers four methods and does not establish superiority over the published field. ActStress-Bench is an anonymous artifact released for peer review. All four datasets were recorded in laboratory protocols with healthy adults; none of the results speaks to stress in daily life, where transitions are frequent and the first minute of a new condition is hardest.

## 6. Conclusions

Label-free personalization, which uses a new user’s first rest phase and unlabeled session but no stress label, gave higher mean subject-independent stress-detection accuracy in all evaluated model–dataset combinations on four datasets, with 95% CIs excluding zero on PhysioNet, Stress-Predict and EmoPairCompete, and on a pre-registered locked test with task-versus-rest labels, personalization raised accuracy by 10.9 points over a population LightGBM; a classical pipeline given the same personal inputs matched the personalized graph model, so the gain belongs to personalization, not to the architecture. These results are offline and transductive. The gain came from the combined pipeline, combined threshold alignment with better within-person ranking, and remained resolved against a population model with a tuned global threshold on two of the four datasets; online it held on PhysioNet and Stress-Predict but not on WESAD, and with little session data it held on PhysioNet and Stress-Predict but not on WESAD or EmoPairCompete. A classical pipeline given the same personal inputs did not differ detectably from the graph model, although equivalence was not shown. In a comparative re-evaluation under a common split, four recent published methods, run from their released code, were less accurate than PAMG-AT-P on the wrist datasets by 5.5 to 23.7 points; on WESAD, iso-HR and VIAStress were not distinguishable from it. Consistent with earlier multi-dataset comparisons of feature-based and deep or foundation models [11,12], the evidence points to the person’s own unlabeled data, under evaluations that keep the test person’s labels out of every step, rather than to a particular model family.

## Author Contributions

Conceptualization, O.Y. and A.S.; methodology, O.Y.; software, O.Y.; validation, O.Y.; formal analysis, O.Y.; investigation, O.Y.; resources, A.S.; data curation, O.Y.; writing—original draft preparation, O.Y.; writing—review and editing, A.S.; visualization, O.Y.; supervision, A.S.; project administration, A.S. All authors have read and approved the manuscript and its posting as a preprint.

## Funding

This research received no external funding.

## Ethics Statement

This study used only publicly available, de-identified datasets, collected by their authors under the ethical approvals reported in the original publications [13,37,38,40]. No new data were collected.

## Informed Consent Statement

Informed consent was obtained from all participants by the original studies. No new participants were recruited for this secondary analysis.

## Data Availability Statement

All four datasets are public. WESAD [13] is available from the UCI Machine Learning Repository [50] at https://doi.org/10.24432/C57K5T. Stress-Predict [38] is available from its authors’ GitHub repository [51]. The PhysioNet dataset [37] was used in version 1.0.1, https://doi.org/10.13026/he0v-tf17. EmoPairCompete [40] is available from Zenodo under CC BY 4.0 [52] at https://doi.org/10.5281/zenodo.11151714. The code, including the adapters that run iso-HR, ActStress-Bench, TimePatch-SSL and VIAStress in our split (the published code itself is obtained from its authors’ releases and is not redistributed), the pre-registration with its four amendments, the registration log and execution logs, the hashes of the registered files, the scripts of the analyses added after review (Section 3.9), the per-participant results and the script that rebuilds every result table will be made publicly available upon publication at https://github.com/osmyildiz/label-free-stress-personalization. The per-fold prediction files are large and are available from the corresponding author on request.

## Acknowledgments

During the preparation of this study and manuscript, the authors used Claude (Opus 5.5, Anthropic) for the purposes of code development, running the analyses, literature searches, and drafting and editing the pre-registration and the manuscript, and Codex (GPT-6.2, OpenAI) for the purposes of reviewing the code, the analysis plan and the manuscript. The authors have reviewed and edited the output and take full responsibility for the content of this publication.

## Competing Interests

The authors declare no competing interests.

## Abbreviations

The following abbreviations are used in this manuscript:

AUPRC: area under the precision–recall curve
AUROC: area under the receiver operating characteristic curve
BA: balanced accuracy
BVP: blood volume pulse
CI: confidence interval
CNN: convolutional neural network
CORAL: correlation alignment
ECE: expected calibration error
EDA: electrodermal activity
EEG: electroencephalography
GPU: graphics processing unit
MCC: Matthews correlation coefficient
MLP: multilayer perceptron
OSF: Open Science Framework
PAMG-AT: physiological attention multi-graph model with adaptive topology
PAMG-AT-P: personalized version of PAMG-AT
SCR: skin conductance response

## Appendix A

**Table A1.** Further metrics on the main mode of each dataset (development: offline; EmoPairCompete: locked primary mode). Mean over participants; balanced accuracy (BA), sensitivity (Sens.), specificity (Spec.) and macro F1 in %. Cal., calibration.

| Dataset | System | BA | Sens. | Spec. | Macro F1 | AUROC | AUPRC | MCC | Brier | ECE | Cal. intercept<sup>a</sup> | Cal. slope<sup>a</sup> |
|---|---|---|---|---|---|---|---|---|---|---|---|---|
| PhysioNet | PAMG-AT-P | 79.4 | 78.2 | 80.6 | 74.0 | 0.873 | 0.742 | 0.538 | 0.154 | 0.174 | −1.65 | 0.73 |
| PhysioNet | Classical, personalized | 77.7 | 81.0 | 74.4 | 70.9 | 0.863 | 0.734 | 0.503 | 0.194 | 0.264 | −1.53 | 2.40 |
| PhysioNet | Classical, population | 69.7 | 56.2 | 83.1 | 66.3 | 0.815 | 0.610 | 0.384 | 0.156 | 0.159 | −0.81 | 1.00 |
| PhysioNet | Clock | 61.5 | 78.4 | 44.7 | 46.1 | 0.676 | 0.636 | 0.179 | 0.234 | 0.291 | −0.95 | 1.93 |
| Stress-Predict | PAMG-AT-P | 74.0 | 69.4 | 78.6 | 73.2 | 0.815 | 0.805 | 0.489 | 0.181 | 0.174 | −0.33 | 0.65 |
| Stress-Predict | Classical, personalized | 72.4 | 72.5 | 72.3 | 70.8 | 0.797 | 0.776 | 0.460 | 0.199 | 0.208 | −0.44 | 1.50 |
| Stress-Predict | Classical, population | 63.3 | 64.7 | 61.9 | 59.8 | 0.723 | 0.645 | 0.296 | 0.236 | 0.180 | −0.58 | 0.83 |
| Stress-Predict | Clock | 70.6 | 63.9 | 77.2 | 70.5 | 0.816 | 0.668 | 0.411 | 0.194 | 0.174 | −0.06 | 2.82 |
| WESAD | PAMG-AT-P | 94.3 | 95.3 | 93.3 | 93.8 | 0.961 | 0.911 | 0.887 | 0.059 | 0.060 | −0.02 | 1.00 |
| WESAD | Classical, personalized | 95.8 | 95.1 | 96.6 | 95.6 | 0.990 | 0.979 | 0.923 | 0.038 | 0.066 | 0.59 | 2.85 |
| WESAD | Classical, population | 88.3 | 82.8 | 93.9 | 87.3 | 0.950 | 0.926 | 0.784 | 0.093 | 0.101 | −0.03 | 1.38 |
| Dataset | System | BA | Sens. | Spec. | Macro F1 | AUROC | AUPRC | MCC | Brier | ECE | Cal. intercept<sup>a</sup> | Cal. slope<sup>a</sup> |
| WESAD | Clock | 87.1 | 89.2 | 85.0 | 86.1 | 0.863 | 0.752 | 0.737 | 0.149 | 0.303 | −3.24 | 7.51 |
| EmoPairCompete | PAMG-AT-P | 73.5 | 73.7 | 73.4 | 70.3 | 0.819 | 0.729 | 0.463 | 0.202 | 0.211 | −0.61 | 0.71 |
| EmoPairCompete | Classical, personalized | 73.5 | 72.9 | 74.1 | 68.8 | 0.798 | 0.684 | 0.457 | 0.207 | 0.222 | −0.85 | 0.94 |
| EmoPairCompete | Classical, population | 62.7 | 48.2 | 77.2 | 59.9 | 0.685 | 0.514 | 0.250 | 0.230 | 0.189 | −0.55 | 0.57 |
| EmoPairCompete | Clock | 51.4 | 57.7 | 45.1 | 47.1 | 0.531 | 0.320 | 0.028 | 0.250 | 0.186 | −0.86 | 15.17 |

<sup>a</sup> Median over participants, from a logistic recalibration of the outcome on the logit.

## Notes

https://doi.org/10.24432/C57K5T

https://github.com/italha-d/Stress-Predict-Dataset

https://doi.org/10.13026/he0v-tf17

https://doi.org/10.5281/zenodo.11151714

### Competing Interest Statement

The authors have declared no competing interest.

